# From Structural Information to Conformational Ensembles: Modeling Protocols with CABS-flex

**DOI:** 10.64898/2026.12.17.774829

**Authors:** Chandran Nithin, Sebastian Kmiecik

## Abstract

Protein conformational ensembles provide insights into molecular flexibility and interactions that cannot be obtained from static structures alone. Here, we demonstrate the capabilities of CABS-flex standalone 3, an open-source command-line package for protein flexibility analysis, peptide structure prediction, and flexible protein–peptide docking, through practical modeling protocols. A central feature is the use of distance restraints, through which experimental or predicted structural information can be incorporated to guide conformational sampling. We show how restraint schemes and sampling parameters can be adapted to specific modeling objectives. The protocols cover near-native protein flexibility simulations, de novo modeling of linear and cyclic peptides, including disulfide-constrained structures, and global and contact-guided peptide docking. We further demonstrate how reconstructed conformational ensembles can be analyzed and visualized, and explore their use in downstream small-molecule docking. Together, these examples highlight the versatility of CABS-flex standalone 3 in designing restraint-guided modeling protocols for diverse structural biology applications. The established CABS framework also provides opportunities for future integration with AI-based methods, including machine-learned potentials and adaptive sampling strategies.

CABS-flex standalone 3 is freely available at https://cabsflex.lcbio.pl, with source code at https://github.com/LCBio/CABSflex_standalone.

**Significance statement (for a broad audience):** Proteins and peptides are flexible molecules, and understanding their behavior often requires exploring multiple structures rather than relying on a single static model. This article presents practical protocols for using CABS-flex standalone 3, an open-source command-line software package, to simulate protein flexibility, model peptide structures, and investigate protein–peptide interactions. The software also allows researchers to incorporate experimental or predicted structural information to guide simulations and explore alternative molecular conformations.

## Introduction

Proteins and peptides populate ensembles of conformations, whereas experimentally determined or predicted structures typically provide only limited representations of this structural diversity. Such ensembles are important for understanding protein flexibility, peptide conformational preferences, and molecular recognition, including the formation of protein–peptide complexes. Computational methods that efficiently generate and explore these ensembles can therefore complement static structural models. CABS-flex standalone 3 is an open-source Python 3 command-line package that combines coarse-grained conformational sampling with all-atom structure reconstruction to generate ensembles of protein conformations, peptide structures, and protein–peptide complexes (Nithin et al. 2026). Its implementation and a summary of previously published benchmark results are presented in the accompanying Application Note in *Bioinformatics* (Nithin et al. 2026).

The package builds on the CABS coarse-grained model, which combines a reduced protein representation, knowledge-based statistical potentials, and Monte Carlo conformational sampling (Kolinski 2004; Kmiecik et al. 2016). Earlier CABS-based tools included CABS-flex, developed for near-native protein flexibility simulations, and CABS-dock, developed for flexible peptide docking without prior knowledge of the binding site (Nithin et al. 2024; Kurcinski et al. 2020). Both tools were also released as standalone packages, providing command-line access to protein flexibility simulations and peptide–protein docking, respectively (Kurcinski et al. 2019a,b). Subsequent developments introduced peptide modeling, pLDDT-guided restraints, and extended capabilities in the CABS-flex 3.0 web server (Badaczewska-Dawid et al. 2024; Wróblewski and Kmiecik 2024; Wróblewski et al. 2025). CABS-flex standalone 3 integrates these developments into a unified, configurable command-line platform for protein and peptide modeling. Unlike the web server, which provides predefined workflows through a graphical interface, the standalone package offers direct control over simulation parameters, restraint definitions, and analysis options, facilitating customized protocols, batch processing, and integration into computational pipelines. The package also incorporates deep-learning-based all-atom reconstruction using cg2all (Heo and Feig 2024).

A key feature of CABS-flex standalone 3 is its flexibility in defining structural restraints and configuring conformational sampling. Distance restraints can be generated automatically from an input structure using schemes that take secondary structure or prediction confidence into account. Users can also specify restraints manually to incorporate experimental or predicted structural information. By modifying restraint definitions, weights, and sampling parameters, users can guide conformational exploration according to specific modeling objectives. This level of control extends the utility of CABS-flex beyond predefined workflows, enabling customized simulations and integration with downstream computational methods.

Here, we demonstrate the capabilities of CABS-flex standalone 3 through practical, example-based protocols covering protein flexibility analysis, peptide structure prediction, and flexible protein–peptide docking. We illustrate how restraint schemes and sampling settings can be adapted to different modeling tasks, how generated ensembles can be analyzed and visualized, and how they can support downstream applications, including small-molecule docking.

### CABS-flex Standalone 3: Modeling Framework and Basic Workflows

The architecture, implementation, and principal capabilities of CABS-flex standalone 3 are described in the accompanying *Bioinformatics* Application Note (Nithin et al. 2026). Here, we briefly outline the underlying modeling framework and focus on the practical aspects of simulation setup, restraint definition, and structural refinement needed to understand and reproduce the protocols presented below.

### CABS Representation and Conformational Sampling

The CABS coarse-grained model represents each amino acid residue using up to four pseudoatoms: the Cα atom (CA), Cβ atom (CB; absent in glycine), side-chain center of mass (SC; absent in glycine and alanine), and center of the peptide bond (cp) (Figure 1). The CABS force field employs knowledge-based statistical potentials derived from structural regularities observed in experimentally determined protein structures. It incorporates local backbone conformational preferences, pairwise side-chain interactions, coarse-grained hydrogen bonding, implicit solvent effects, and optional distance restraints (Kolinski 2004; Kmiecik et al. 2016).

**Figure 1.**
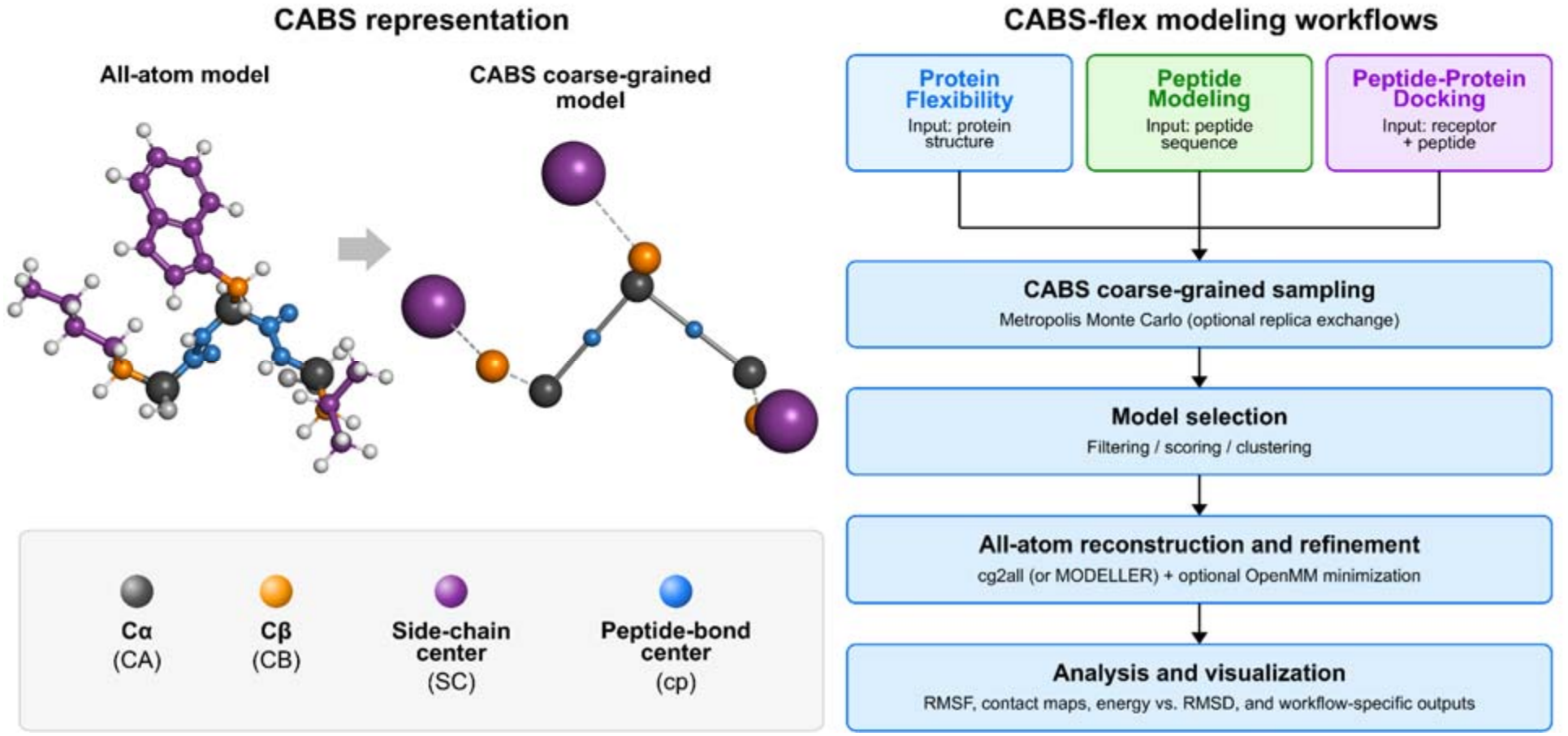
CABS coarse-grained representation and modeling workflows in CABS-flex standalone 3. The CABS representation is illustrated using a Lys–Trp–Leu tripeptide fragment, comparing its all-atom and coarse-grained models. Each residue is represented by up to four pseudoatoms: Cα (CA), Cβ (CB), side-chain center (SC), and peptide-bond center (cp). The workflow diagram summarizes three principal applications: protein flexibility simulation, peptide structure modeling, and peptide–protein docking. Following workflow-specific input preparation, all three employ CABS coarse-grained Monte Carlo sampling, model selection through filtering, scoring, and clustering, all-atom reconstruction and refinement, and structural analysis and visualization.

Conformational space exploration is driven by Metropolis Monte Carlo (MC) sampling organized at three hierarchical levels: annealing cycles (`-a`), MC cycles per annealing cycle (`-y`), and elementary MC steps per cycle (`-s`). A simulation with A annealing cycles, Y MC cycles, and S steps per cycle performs A × Y × S elementary MC steps per replica and saves A × Y conformations. Sampling can be performed at constant reduced temperature or using simulated annealing schedules, controlled by `--temperature`. Multiple replicas at staggered reduced temperatures can also be used for replica-exchange Monte Carlo sampling, configured through `--replicas` and `--replicas-dtemp`. These parameters allow users to adjust the extent of conformational exploration and computational cost.

### Modeling Workflows

CABS-flex standalone 3 supports three principal modeling workflows that share a common simulation engine but address different structural problems (Figure 1). Protein flexibility simulation starts from a protein structure and samples conformational variability around the input conformation, with the extent and distribution of flexibility controlled by structural restraints. Peptide structure modeling starts from an amino acid sequence, optionally supplemented with secondary-structure information or distance restraints, and generates candidate conformations of linear, backbone-cyclic, or disulfide-constrained peptides. Peptide–protein docking combines a receptor structure with a peptide sequence or starting structure to explore alternative peptide positions, orientations, and internal conformations, with optional contact restraints to guide sampling toward a selected binding region.

The three workflows share a common computational pipeline comprising input preparation, coarse-grained Monte Carlo sampling, model selection through filtering and clustering, and all-atom reconstruction of representative structures. By default, clustering selects ten medoids, yielding protein conformations, peptide structures, or peptide–protein poses, depending on the modeling task. The resulting ensembles can be analyzed using residue-level fluctuation profiles, contact maps, structural comparisons, and workflow-specific scoring and visualization tools. The protocols presented below illustrate how to configure and interpret these calculations, while a complete command-line reference and additional examples are available in the online documentation.

### Availability, Installation, and Verification

CABS-flex standalone 3 is implemented in Python 3 and distributed as open-source software for Linux and macOS, with Windows supported through WSL 2. Installation uses a provided script that configures Micromamba environments, including a separate environment for the default cg2all reconstruction engine to avoid dependency conflicts. Source code is available at https://github.com/LCBio/CABSflex_standalone (GitLab mirror: https://gitlab.com/lcbio1/CABSflex_standalone), and full documentation is provided at https://cabsflex.lcbio.pl.

The package can be installed using:

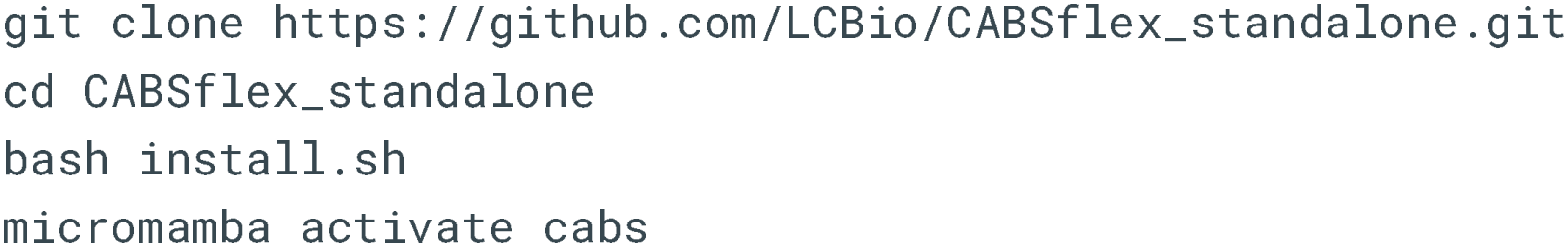

A short test simulation can be used to verify the installation:

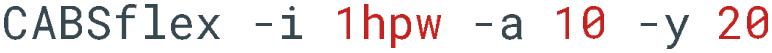

Successful execution generates ten representative all-atom models (`model_1.pdb` through `model_10.pdb`) in the `output_pdbs/` directory. This test verifies both coarse-grained sampling and the reconstruction environment before more demanding calculations are performed.

### Structural Restraints and Sampling Control

Distance restraints are a central component of CABS-flex simulations, providing a means of controlling conformational exploration and incorporating structural information into protein flexibility simulations, peptide structure modeling, and peptide–protein docking. A distance restraint defines a preferred separation between two CABS pseudoatoms, together with an allowed tolerance and an energetic penalty for deviations beyond that tolerance. The restraint potential is zero within the specified distance interval and increases linearly outside it, with penalty weights controlling the strength of the constraint (Figure 2A). Restraints can be generated automatically from an input structure or supplied explicitly, allowing users to influence both the extent and spatial distribution of conformational sampling.

**Figure 2.**
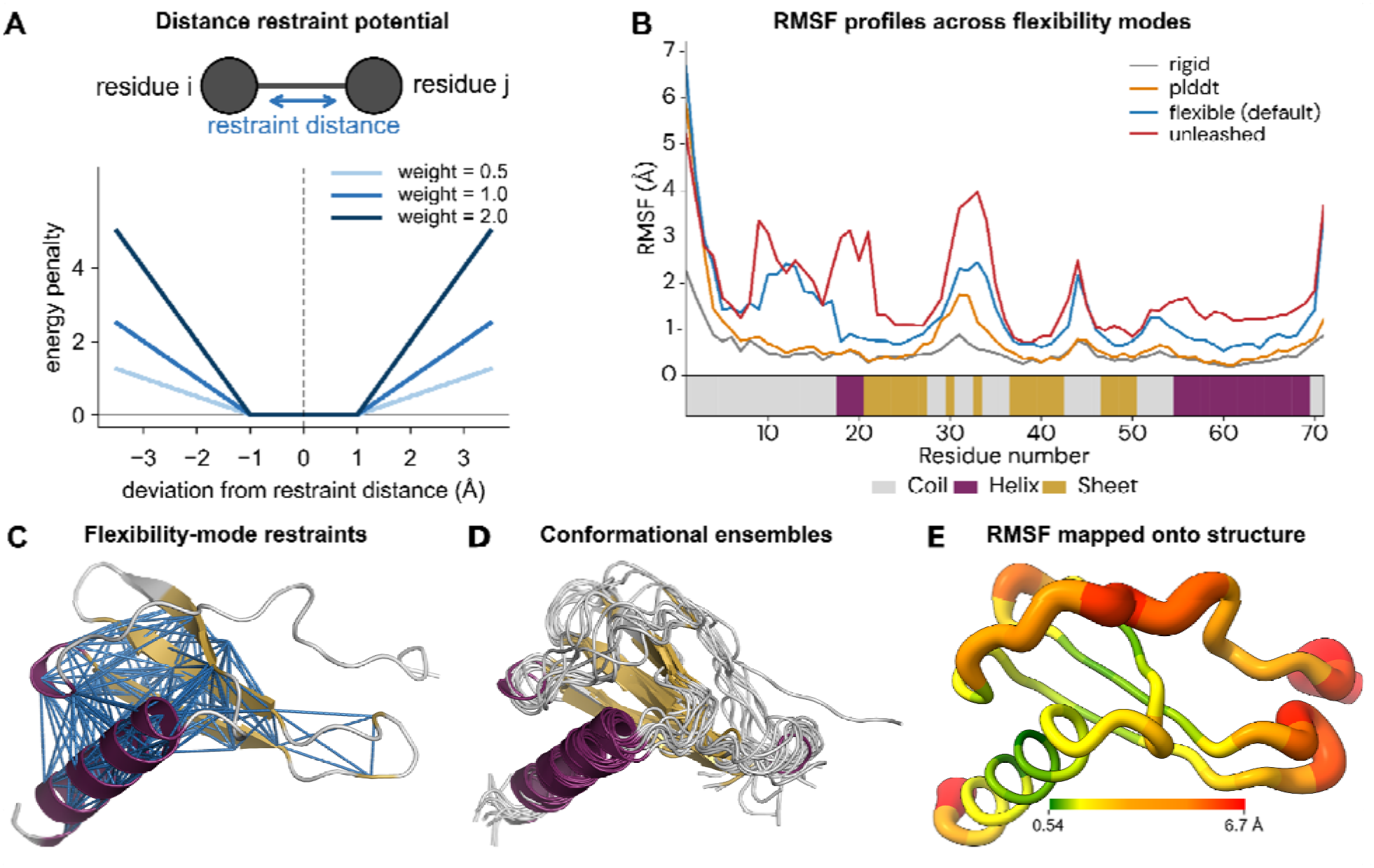
Distance restraints and their application to protein flexibility simulations. (A) Schematic representation of a flat-bottomed distance restraint potential with a default ±1.0 Å tolerance and linear penalties scaled by restraint weight. (B) Residue-wise RMSF profiles of interleukin-8 (IL-8; UniProt P10145) across four flexibility modes, with secondary structure elements indicated below. (C) Distance restraints automatically generated in the default `flexible` mode, mapped onto the AlphaFold-predicted IL-8 structure. (D) Representative conformations from the resulting ensemble. (E) RMSF values mapped onto the protein backbone using a green-to-red color gradient and variable tube thickness, indicating regions of lower and higher flexibility, respectively.

### Flexibility Modes and Validation of Conformational Ensembles

CABS-flex standalone 3 provides several restraint-generation modes (`-g`, `--protein-restraints`) that control the extent and spatial distribution of protein flexibility. The `flexible` mode preserves selected contacts associated with regular secondary-structure elements while allowing greater mobility in other regions. The `rigid` mode applies a more extensive restraint network to preserve the starting conformation, whereas `plddt` uses AlphaFold prediction confidence to modulate restraint assignment. The `unleashed` mode omits automatically generated protein restraints, allowing broader conformational exploration. Additional `manual` and `ss1` modes support alternative restraint definitions. The effects of the main flexibility modes on conformational sampling are illustrated in the IL-8 protocol below (Figure 2B–E).

Automatic restraint generation is controlled by a minimum sequence separation (GAP) and lower and upper distance limits (MIN/MAX). The default parameters are `flexible 3 3.8`

`11.5` for protein flexibility simulations and `rigid 5 5.0 15.0` for receptor structures in docking workflows. These parameters determine which residue pairs are eligible for restraint generation and can be modified to adjust the distribution and extent of structural constraints.

The restraint schemes underlying the current flexibility modes have been evaluated against all-atom molecular dynamics (MD) simulations and experimental NMR ensembles. The current CABS-flex standalone 3 modes `flexible`, `rigid`, `plddt`, and `unleashed` correspond to schemes previously described as SS2, All, Category, and no restraints, respectively. A summary of the corresponding validation benchmarks and performance metrics is provided in Table 1 of Nithin et al. (2026).

Early benchmarking against the microMoDEL dataset of 29 proteins demonstrated correlations of 0.71–0.74 between CABS-derived and MD-derived residue fluctuation profiles for the scheme corresponding to the current `flexible` mode, compared with 0.61–0.64 for simulations corresponding to `unleashed`. The reference MD simulations employed four force fields: AMBER, CHARMM, GROMOS, and OPLS (Jamroz et al. 2013). An independent comparison with 140 experimental NMR ensembles yielded a mean Spearman correlation of 0.72 ± 0.15 for the scheme corresponding to `flexible` (Jamroz et al. 2014).

More recently, the schemes corresponding to `rigid` and `plddt` were evaluated against the ATLAS dataset comprising 1,389 protein chains simulated using the CHARMM36m force field. The reported RMSF correlations were approximately 0.73 for `rigid` and 0.79 for `plddt` (Wróblewski and Kmiecik 2024). Together, these studies support the ability of CABS-based conformational sampling to reproduce important features of residue-level flexibility observed in all-atom MD and experimental NMR ensembles. The choice of restraint mode should nevertheless reflect the properties of the modeled protein and the simulation objectives. For example, the ATLAS benchmark largely represents globular proteins sampled around their native structures, whereas the `flexible` mode permits broader local rearrangements. Users should therefore select the restraint scheme according to the expected conformational behavior rather than relying solely on aggregate benchmark correlations.

### User-Defined Distance Restraints

User-defined restraints allow specific structural relationships to be introduced into CABS-flex simulations. They can be defined between Cα–Cα or side-chain pseudoatom pairs using `--ca-rest-add` and `--sc-rest-add`, respectively, or supplied through restraint files using `--ca-rest-file` and `--sc-rest-file`. Each restraint specifies two residue identifiers, a target distance, and a weight, with optional parameters controlling tolerance widths and asymmetric penalties.

For the four-field format, the default tolerance width is 1.0 Å for Cα restraints and 0.0 Å for side-chain restraints. A default Cα restraint has a penalty-free interval of ±1.0 Å around the target distance, with deviations outside this interval penalized linearly according to the assigned weight (Figure 2A). Restraints therefore favor the specified geometrical relationships without fixing interresidue distances exactly.

For example, the contact-guided peptide–protein docking calculation described below uses:

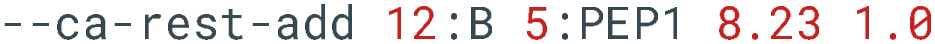

This defines a Cα–Cα restraint between residue 12 of receptor chain B and residue 5 of the first peptide, with a target distance of 8.23 Å and a weight of 1.0. The corresponding penalty-free interval is 7.23–9.23 Å. Multiple restraints can be entered individually or loaded from a file.

### Restraint files accept three record formats

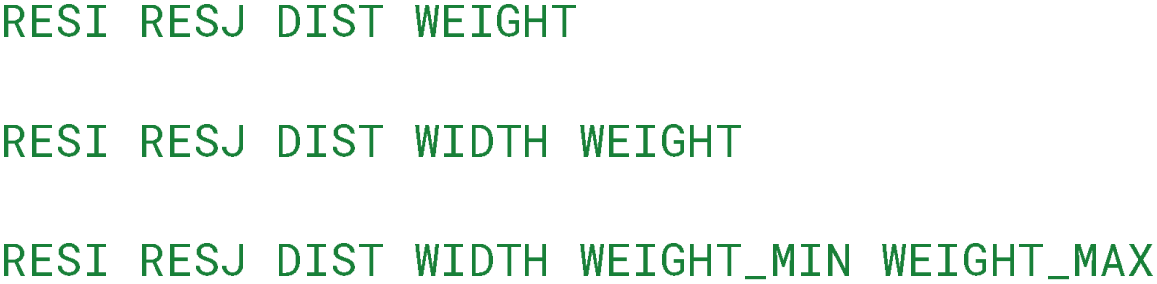

The formats allow users to specify a common penalty weight, an explicit tolerance width, or separate weights for distances below and above the permitted interval, respectively. In peptide modeling and docking workflows, peptide residues are identified using reserved labels such as `PEP1` and `PEP2`, rather than chain identifiers from input peptide structures.

Additional global controls allow users to modify restraint strength and coverage. The `--ca-rest-weight` and `--sc-rest-weight` options independently scale penalties for distances below and above the permitted interval, while `--protein-restraints-retain` controls the fraction of automatically generated protein restraints retained during sampling. Modifying these parameters can alter both the conformational space explored and the extent to which the input structure is preserved.

Backbone cyclization and disulfide bonds are also represented through distance restraints during coarse-grained sampling. By default, backbone cyclization uses a terminal Cα–Cα restraint with a target distance of 3.8 Å, while disulfide bonds are represented by SC–SC restraints with a target distance of 2.0 Å, both with unit weights. These restraints guide sampling toward the required geometries, whereas the corresponding covalent connectivity is established during subsequent all-atom reconstruction.

When defining a restraint from an NMR measurement, a cross-link, or a predicted residue contact, users must first translate that information into a distance between the corresponding CABS pseudoatoms. The target distance and tolerance should account for the geometry of the atoms or groups involved and the uncertainty of the source information. Other sources of information, such as SAXS, HDX-MS, or mutagenesis data, may help identify flexible regions, potential interaction sites, or structural arrangements without defining unique residue–residue distances. Such information can guide restraint selection or the evaluation of sampled ensembles. Restraint weights control the influence of supplied information relative to other energy terms and should not be interpreted as calibrated probabilities of correctness. Users can assess how strongly a result depends on a particular restraint by varying its target distance, tolerance, or weight, or by repeating the simulation with that restraint omitted.

### All-Atom Reconstruction and Refinement

The coarse-grained conformations generated by CABS-flex are reconstructed to all-atom resolution for structural interpretation, visualization, and downstream applications. Earlier versions of CABS-flex relied on MODELLER (Webb and Sali 2016) for all-atom reconstruction, using the coarse-grained Cα coordinates as structural restraints during iterative optimization. In CABS-flex standalone 3, MODELLER has been replaced as the default by cg2all, a deep-learning-based method that reconstructs backbone and side-chain coordinates from reduced protein representations (Heo and Feig 2024). Unlike the restraint-based optimization employed by MODELLER, cg2all generates atomic coordinates directly using a trained neural network, enabling rapid reconstruction of large conformational ensembles. The method also permits small adjustments to the input Cα positions during reconstruction, potentially accommodating local geometric imperfections in coarse-grained models. MODELLER remains available as an alternative through the `--aa-method` option.

For peptides containing backbone cyclization or disulfide bonds, reconstruction requires additional treatment of covalent topology. When cg2all is selected, CABS-flex automatically uses a hybrid procedure in which cg2all first generates all-atom coordinates, followed by a short MODELLER step that applies the appropriate chemical topology patches and adjusts the local geometry around the covalent linkage. MODELLER can also perform the complete reconstruction procedure when selected explicitly.

Following reconstruction, OpenMM energy minimization (Eastman et al. 2024) can be applied to reduce steric clashes and improve local geometry. The standard procedure uses the Amber ff19SB force field (Tian et al. 2020) in vacuum, with up to 500 minimization iterations. Hydrogen atoms are added for the energy calculation and removed from the final heavy-atom output. Minimization is enabled by default for representative medoid models, while complete trajectories can be reconstructed and minimized separately when requested.

In our experience with the CABS-flex reconstruction pipeline, local energy minimization is particularly useful for resolving steric overlaps remaining after cg2all reconstruction. To illustrate its practical effect, we examined six structurally diverse proteins converted from experimental structures into the CABS representation and subsequently reconstructed without conformational sampling. The raw cg2all reconstructions showed clashscores ranging from 137 to 216, which decreased to 0.6–9.5 following OpenMM minimization. This substantial reduction in steric clashes was accompanied by an average increase in Cα RMSD of approximately 0.34 Å relative to the experimental structures. These results illustrate the practical benefit of combining cg2all reconstruction with local energy minimization, which substantially reduces steric clashes while introducing relatively small changes in backbone geometry. Detailed numerical results are available in the CABS-flex documentation (https://cabsflex.lcbio.pl/all-atom-reconstruction.html).

### Modeling Protocols

The remainder of this article presents five modeling protocols, each built around a worked example and ordered by the kind of structural information supplied to the simulation: protein flexibility simulation from a single input structure (Protocol 1); de novo peptide structure modeling from sequence, secondary structure and covalent topology (Protocol 2); global and contact-guided peptide–protein docking (Protocol 3); docking of cyclic peptides, with the binding region defined only approximately (Protocol 4); and visualization and interactive analysis of docking trajectories (Protocol 5). A closing case study, presented outside the protocol sequence because it reports an exploratory result rather than an established procedure, examines CABS-flex conformational ensembles as receptor input for small-molecule docking.

Each protocol states the input, the command, the expected output, and the interpretation of the result. Commands are given in full, with sampling options written out even where they restate CABS-flex defaults, so that the parameters governing a calculation are visible in one place; the text indicates which options depart from the default behavior. All examples start from structures and sequences available in public databases, and the corresponding input files, complete commands and output files are deposited in the accompanying Mendeley Data repository.

### Protocol 1 | Protein Flexibility Simulation: Restraint Selection and Ensemble Analysis

#### Objective

Generate protein conformational ensembles using different restraint modes and analyze the resulting flexibility profiles.

#### Input

A flexibility simulation starts from a local structure file or a four-character PDB identifier, in which case CABS-flex automatically retrieves the corresponding structure from the Protein Data Bank. To illustrate a more customized workflow, we use human interleukin-8 (IL-8; UniProt P10145). The input structure was prepared from the AlphaFold DB model AF-P10145-F1 by extracting residues 29–99, corresponding to the 71-residue mature secreted chain, and renumbering them 1–71. The resulting structure, retaining pLDDT values in the B-factor column, was saved as IL8_AF.pdb.

#### Minimal command

A flexibility simulation with default settings requires only an input structure:

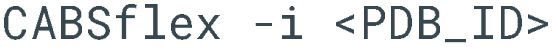

or, for a local structure file:

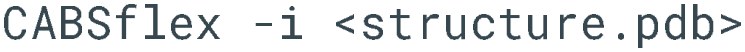

#### Command used here

The following command specifies the default flexible restraint scheme, explicit sampling parameters, and additional analysis outputs:

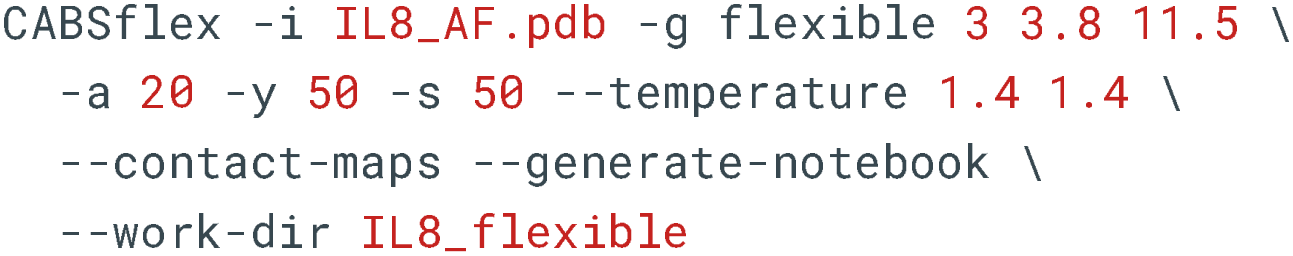

To obtain the four flexibility modes compared below, substitute `-g rigid`, `-g plddt --protein-plddt pdb` or `-g unleashed` for `-g flexible 3 3.8 11.5`, leaving all other options unchanged.

#### Defaults and deviations

All sampling options given above restate CABS-flex defaults: 20 annealing cycles (`-a`), 50 Monte Carlo cycles per annealing cycle (`-y`), 50 Monte Carlo cycles between recorded frames (`-s`), and a single replica at a constant reduced temperature of 1.4 (`--temperature`; the corresponding CABS-dock default is a 2.0 → 1.0 schedule over ten replicas). The `flexible 3 3.8 11.5` scheme is likewise the default for protein flexibility simulations. We write these values out so that the parameters governing the calculation appear in one place; only `--contact-maps` and `--generate-notebook` extend the default output.

#### Expected output

The simulation generates 1,000 conformations, which CABS-flex clusters to select ten representative medoids for all-atom reconstruction. CABS-flex writes representative structures to `output_pdbs/`, RMSF profiles to `plots/`, and the requested contact maps to `contact_maps/`. The B-factor column of `output_pdbs/start_rmsf.pdb` stores residue-level RMSF values for structural visualization. The `--generate-notebook` option produces an HTML report and an editable Jupyter notebook containing structural views and analysis plots.

For IL-8, the residue-wise RMSF profiles in Figure 2B show that the `rigid` and `plddt` modes produce relatively restricted fluctuations, whereas `flexible` permits greater mobility outside regular secondary-structure elements. The `unleashed` mode, which omits automatic protein restraints, allows broader conformational exploration. For the default `flexible` mode, Figure 2 shows the restraint network on the input structure (C), representative conformations from the resulting ensemble (D), and residue-wise RMSF mapped onto the backbone (E).

#### Timing

The IL-8 simulation (71 residues) completed in 3 min 26 s on a single core of an AMD Ryzen 9 5950X processor. For comparison, a 263-residue protein required approximately 15 min under default settings on the same processor (Nithin et al. 2026).

#### Troubleshooting

- AlphaFold DB models span the full UniProt sequence, which for precursor entries includes signal peptides and propeptides. Trim the model to the chain of interest before simulation and record the residue range; an uncleaved terminal segment dominates the RMSF profile and distorts the comparison between restraint modes.
- The `plddt` mode requires per-residue pLDDT values retained in the B-factor column. Experimental structures carry crystallographic B-factors in that column, which are not interchangeable with pLDDT.
- Contact-map generation scales quadratically in memory with system size and can exceed the memory required by the simulation itself; omit `--contact-maps` for large systems.
- Representative medoid models are energy-minimized by default; `--aa-minimize false` retains the raw reconstructed coordinates.
- CABS-flex rebuilds the medoids only (`--aa-rebuild M` default). Request complete all-atom trajectories explicitly with `--aa-rebuild T` or `A`.
- To judge whether sampling suffices, compare RMSF profiles, contact patterns and representative conformations across independent runs or longer simulations. The `-a` and `-y` parameters determine the number of saved conformations, whereas `-s` controls the number of Monte Carlo steps between recorded frames. Temperature provides an additional means of controlling conformational exploration, although the MC trajectory has no calibrated physical timescale.

### Protocol 2 | Peptide Structure Modeling: Linear, Cyclic, and Disulfide-Constrained Peptides

#### Objective

Model linear, backbone-cyclic, and disulfide-constrained peptide structures using sequence and optional structural restraints.

#### Input

CABS-flex standalone 3 enables peptide structure modeling directly from an amino acid sequence, optionally supplemented with secondary-structure assignments, distance restraints, and covalent topology information (Badaczewska-Dawid et al. 2024). Secondary-structure information is particularly important in CABS modeling because the knowledge-based statistical potentials account for local secondary-structure preferences, influencing the conformations favored during Monte Carlo sampling. Providing predicted secondary structure is therefore recommended, especially when modeling peptides without an experimentally determined structure. CABS-flex accepts three-state secondary-structure assignments (H, helix; E, extended strand; C, coil), appended to the amino acid sequence after a colon. When secondary structure is not supplied, CABS-flex can optionally use NetSurfP-3.0 for sequence-based prediction (Høie et al. 2022), provided you have installed and configured the predictor. Otherwise, CABS-flex assigns coil (C) to every peptide residue. Assignments should reflect the available structural evidence; specify uncertain regions as coil rather than imposing unsupported helix or strand preferences.

#### Minimal command

Modeling from sequence alone, and from sequence with a secondary-structure assignment:

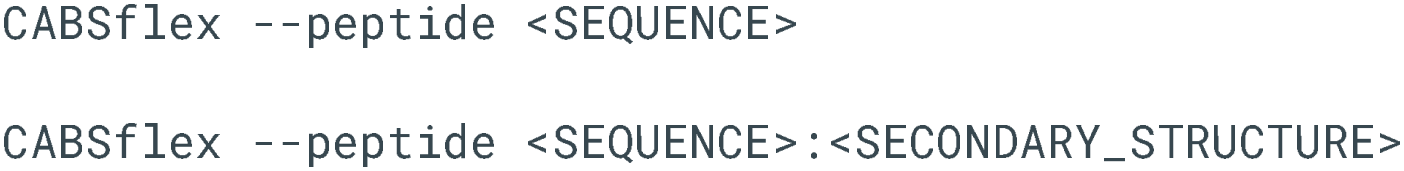

#### Defaults and deviations

The examples below leave sampling at the CABS-flex defaults (20 annealing cycles, 50 Monte Carlo cycles, 50 steps between recorded frames, one replica at a constant reduced temperature of 1.4); where these options appear in a command they restate the default. Restraints represent backbone cyclization and disulfide connectivity, with default target distances of 3.8 Å and 2.0 Å respectively and unit weights. Only `--random-seed`, `--ca-rest-file`, `--backbone-cyclization`, `--disulfide-bonds` and `--work-dir` depart from a bare run.

#### Expected output

Each calculation returns ten representative medoids reconstructed to all-atom resolution in `output_pdbs/`, together with the standard analysis outputs. For each peptide below, we report both the top-ranked model (rank-1) and the retrospectively selected best-of-ten model relative to the experimental reference.

Chignolin (PDB 1UAO), a ten-residue peptide with the sequence GYDPETGTWG, illustrates linear peptide modeling. The following command combines a secondary-structure assignment with explicit sampling parameters:

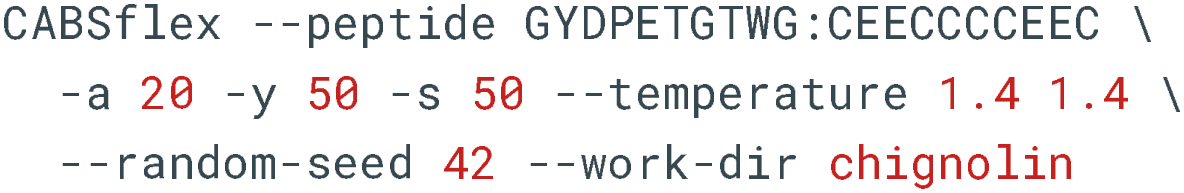

CABS-flex starts the peptide from a random-coil conformation and samples it by Monte Carlo. It then filters and clusters the sampled conformations and rebuilds ten representative medoids to all-atom resolution. The closest reconstructed model has a Cα RMSD of 0.93 Å relative to the best-matching deposited NMR conformer (Figure 3C), compared with 1.66 Å for the top-ranked model.

**Figure 3.**
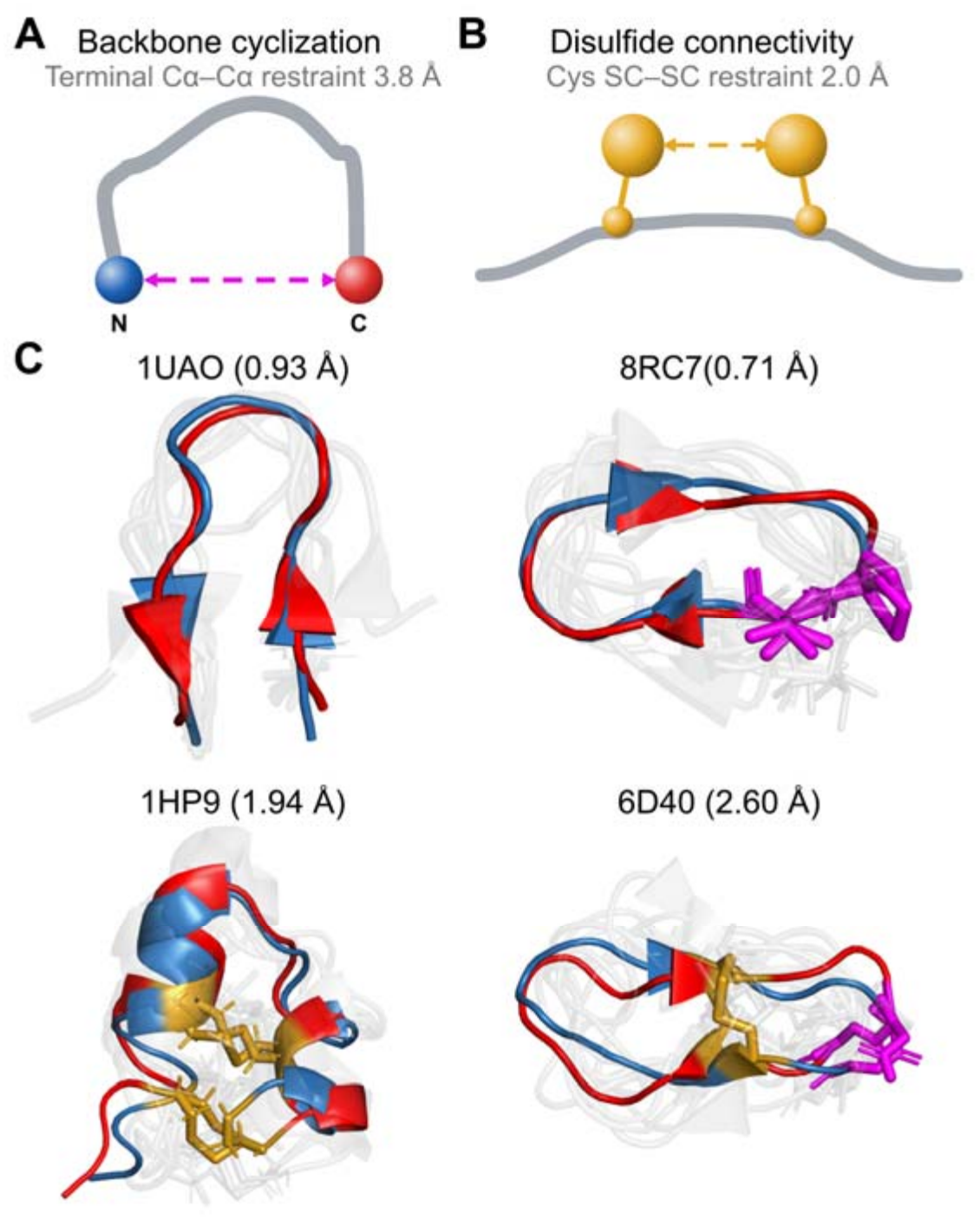
Structure modeling of linear, cyclic, and disulfide-constrained peptides using CABS-flex standalone 3. (A) Schematic representation of backbone cyclization through a terminal Cα–Cα restraint. (B) Disulfide connectivity represented by a restraint between cysteine side-chain pseudoatoms. (C) Reconstructed models of chignolin (PDB 1UAO), gramicidin S (8RC7), κ-hefutoxin (1HP9), and SFTI-1 (6D40), compared with their experimental structures. Gray traces show the modeled conformational ensembles, blue structures indicate the best reconstructed models, and red structures correspond to the experimental reference conformations. Backbone cyclization and disulfide linkages are highlighted in magenta and yellow, respectively.

Additional restraints represent the covalent topology of backbone-cyclic and disulfide-constrained peptides during coarse-grained sampling (Figure 3A,B). Backbone cyclization introduces a distance restraint between the terminal Cα atoms (default target distance 3.8 Å), whereas a restraint between the side-chain pseudoatoms of the specified cysteine residues represents disulfide connectivity (default target distance 2.0 Å). Both use unit restraint weights by default. All-atom reconstruction then establishes the corresponding covalent linkages, as described above.

Gramicidin S (PDB 8RC7), a cyclic decapeptide antibiotic, illustrates backbone-cyclic modeling. Because its experimental structure contains ornithine and D-phenylalanine, we approximated the peptide with the standard amino acid sequence VKLFPVKLFP (Orn→Lys and D-Phe→L-Phe). The secondary-structure assignment (`CEECCEECCC`) was derived from the experimental 8RC7 structure using DSSP.

The `--backbone-cyclization` option specifies the cyclic topology:

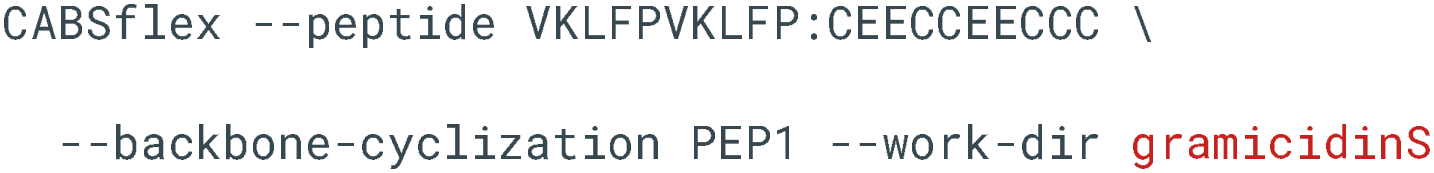

The closest of ten reconstructed models has a Cα RMSD of 0.71 Å relative to the experimental backbone (Figure 3C), compared with 2.22 Å for the top-ranked model. Because standard amino acids replace the noncanonical residues here, this example assesses recovery of the cyclic backbone geometry rather than the complete native stereochemistry.

κ-Hefutoxin (PDB 1HP9), a 22-residue peptide containing two disulfide bonds, Cys4–Cys22 and Cys8–Cys18, demonstrates disulfide-constrained modeling. A separate `--disulfide-bonds` option specifies each connection. The following command also includes additional long-range distance restraints:

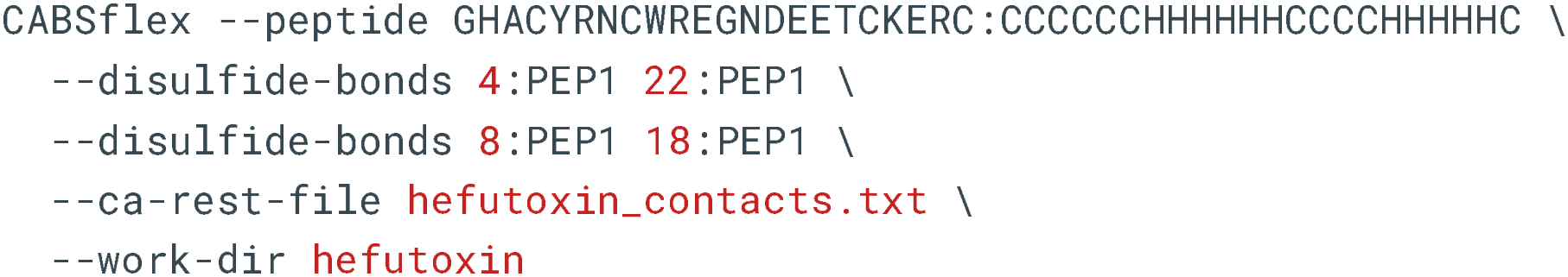

To run the calculation without additional long-range restraints, omit the `--ca-rest-file hefutoxin_contacts.txt` option. To examine the influence of additional structural information, we compared modeling with secondary-structure and disulfide constraints alone against modeling supplemented by 11 reference-derived long-range Cα–Cα restraints. The best-of-ten Cα RMSD decreased from 2.39 Å to 1.94 Å with the additional contacts (Figure 3C). However, the rank-1 RMSD increased from 4.86 Å to 5.28 Å, indicating improved sampling of near-native conformations without a corresponding improvement in model ranking. This illustrates how distance information can guide sampling toward a known fold. Because these contacts come from the experimental reference structure, the comparison demonstrates information-guided reconstruction rather than independent structure prediction.

Finally, the sunflower trypsin inhibitor SFTI-1 scaffold variant (PDB 6D40, chain C) illustrates the combined use of backbone cyclization and disulfide connectivity. The 14-residue peptide contains a backbone cyclization and a Cys3–Cys11 disulfide bond:

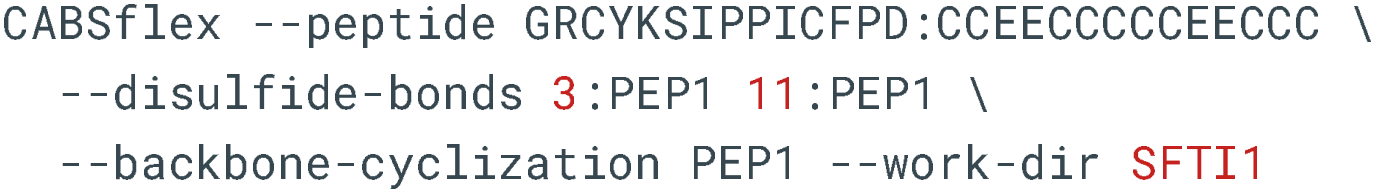

The closest reconstructed model has a Cα RMSD of 2.60 Å relative to the experimental structure (Figure 3C), compared with 2.64 Å for the top-ranked model. This example illustrates the simultaneous application of backbone-cyclization and disulfide restraints. For such peptides, evaluation should consider both the overall backbone fold and the geometry and connectivity of covalent linkages in the reconstructed all-atom models. The largest deviations from the experimental structure occur in the trypsin-binding loop (residues 7–9; Cα deviations of 2.39– 3.82 Å), whereas the backbone-cyclization junction (residues 1 and 14) and disulfide-bonded Cys11 are more closely reproduced (1.04–1.93 Å).

#### Timing

The calculations completed in 1 min 16 s for chignolin (10 residues), 1 min 56 s for gramicidin S (10 residues), 1 min 50 s for κ-hefutoxin (22 residues; both with and without additional contacts), and 1 min 56 s for SFTI-1 (14 residues). All timings were measured on a single core of an AMD Ryzen 9 5950X processor.

### Troubleshooting

- MODELLER is required for backbone-cyclic and disulfide-constrained peptides even under the default cg2all reconstruction, because a MODELLER patching step applies the covalent topology, and MODELLER needs a valid licence key. If MODELLER is absent, CABS-flex logs a warning and writes unpatched coordinates: the models look reasonable but carry no covalent linkage. Verify connectivity in the output structures.
- Use the reserved labels PEP1 and PEP2 for peptide residues, not chain identifiers taken from an input peptide structure.
- Give each disulfide bond as a separate `--disulfide-bonds` option.
- Noncanonical residues and D-amino acids are not represented in the CABS model. Substituting them with standard L-amino acids changes the local conformational preferences, and read the results as recovery of the backbone fold rather than of the native stereochemistry.
- Restraint weights are not calibrated probabilities. Repeating a calculation with selected restraints omitted indicates how strongly the result depends on the supplied information.

### Protocol 3 | Global and Contact-Guided Peptide–Protein Docking

#### Objective

Perform global and contact-guided peptide–protein docking and examine the resulting binding poses.

#### Input

CABS-flex standalone 3 supports flexible peptide–protein docking through the `CABSdock` command, which samples peptide positions, orientations, and internal conformations around a receptor without requiring prior knowledge of the binding site (Kurcinski et al. 2020). As in peptide structure modeling, we recommend a three-state secondary-structure assignment (H, E, C) to improve docking accuracy. Append the assignment to the peptide sequence after a colon. Supply the receptor as a local PDB file or a PDB identifier, with an optional chain identifier following a colon. This protocol uses the complex between the ClpX zinc-binding domain (ZBD) and the SspB-tail (XB) peptide (PDB 2DS8): chain B serves as the docking target, and the six-residue peptide ALRVVK carries its secondary-structure assignment (CCEECC).

#### Minimal command

The minimal command requires a receptor structure and a peptide sequence:

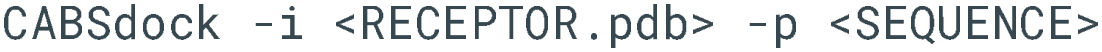

For this system:

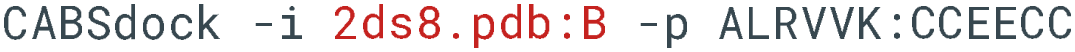

#### Command used here

For the global docking calculation, we additionally supply the experimental complex as a reference for structural evaluation:

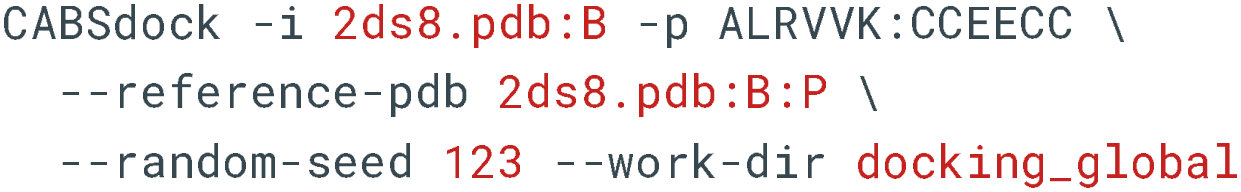

The receptor selection excludes the bound peptide from the simulated system, while `--reference-pdb` provides the experimental complex for calculating peptide RMSD and native-contact recovery. The reference structure serves only for evaluation and does not guide the global docking simulation.

Contact-guided docking introduces a single Cα–Cα distance restraint between receptor residue 12 in chain B and peptide residue 5. The target distance of 8.23 Å comes from the experimental complex, and the restraint carries a weight of 1.0:

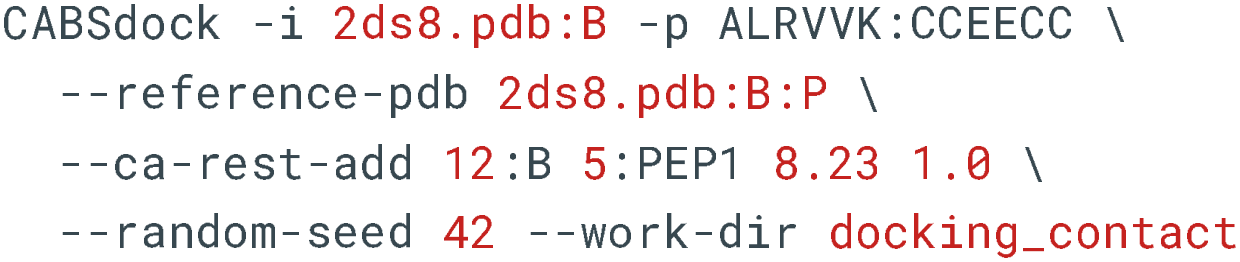

Here, PEP1 identifies the first peptide supplied to the docking calculation. Both simulations use the same receptor and peptide inputs, with an additional contact restraint applied in the guided docking run. Although the contact comes from the experimental structure in this example, restraints in prospective applications may originate from independent experimental observations or predicted interactions. Previous benchmarking demonstrated that incorporating residue–residue contact information can improve the performance of CABS-dock by guiding peptide sampling toward the correct binding region (Blaszczyk et al. 2019).

#### Defaults and deviations

By default, docking employs ten replicas with a reduced-temperature schedule from 2.0 to 1.0, using 20 annealing cycles and 50 Monte Carlo cycles per annealing cycle. This produces 10,000 saved conformations across all replicas. The receptor uses the default rigid restraint scheme (`rigid 5 5.0 15.0`), while the peptide samples binding positions and conformational changes. Both runs therefore leave sampling entirely at the defaults and specify only `--reference-pdb`, `--ca-rest-add`, `--random-seed` and `--work-dir`.

#### Expected output

After filtering and clustering, CABS-dock selects ten representative poses for all-atom reconstruction. Figure 4 shows the effect of the contact restraint, comparing unrestrained docking (Figure 4A) with restraint-guided docking (Figure 4B). In the unrestrained calculation, the 1,000 lowest-energy filtered peptide poses spread broadly over the receptor, whereas the additional restraint concentrates sampling near the experimental binding region. This difference is also apparent among the top 10 models.

**Figure 4.**
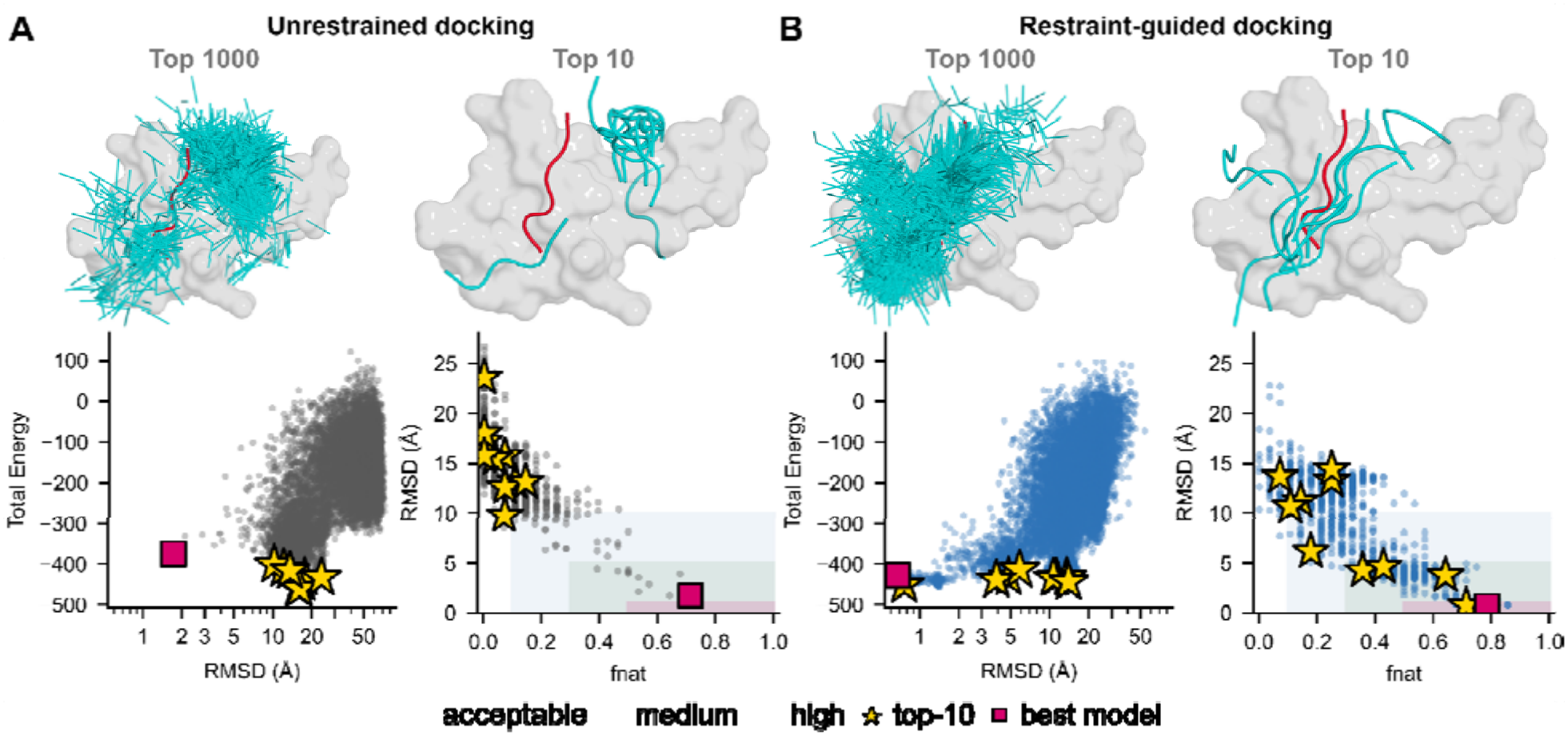
Comparison of unrestrained and restraint-guided peptide–protein docking with CABS-dock. Docking of the SspB-tail peptide (ALRVVK) to the ClpX zinc-binding domain (PDB 2DS8). (A) Unrestrained docking without prior binding-site information. (B) Restraint-guided docking using a single receptor–peptide distance restraint. Each panel shows the 1,000 lowest-energy filtered peptide poses (Top 1000), the top 10 models, total CABS energy versus peptide Cα RMSD, and peptide Cα RMSD versus the fraction of native contacts (fnat). The receptor is shown as a gray surface, sampled peptide conformations in cyan, and the experimental peptide structure in red. Yellow stars indicate the top 10 models, and magenta squares mark the lowest-RMSD sampled conformations. Shaded regions indicate acceptable-, medium-, and high-quality docking categories. The fraction of native contacts (fnat) was calculated using a 5.0 Å heavy-atom distance cutoff. The shaded quality regions are defined by fnat and peptide Cα RMSD thresholds: acceptable (fnat ≥ 0.1 and RMSD ≤ 10 Å), medium (fnat ≥ 0.3 and RMSD ≤ 5 Å), and high (fnat ≥ 0.5 and RMSD ≤ 1 Å).

The energy-versus-RMSD distributions show a shift toward lower peptide Cα RMSD following the introduction of the contact restraint. CABS energy serves as a relative score for comparing poses within each run and does not provide an estimate of binding free energy. The mean RMSD decreases from 35.1 Å to 16.3 Å, while the lowest sampled RMSD decreases from 1.7 Å to 0.7 Å. These minima identify the closest pose sampled in each run, regardless of whether it was selected among the top 10 models.

The RMSD–fnat plots further illustrate the difference in docking quality. None of the top 10 models from unrestrained docking reaches the medium-quality region, whereas four of the top 10 models from restraint-guided docking reach this region or better, including one high-quality pose.

This comparison illustrates how a single contact restraint can substantially influence the sampled peptide poses and the models retained after clustering. Because the restraint comes from the experimental complex, the example demonstrates the effect of supplied structural information rather than independent binding-site prediction. For prospective applications without a reference complex, docking poses can instead be examined for clustering consistency, interface plausibility, and agreement with independent structural evidence. Comparing independent docking trajectories can also provide insight into the binding mechanism. In a recent study of β-endorphin binding to the μ-opioid receptor, this analysis showed that native-like poses were reached more frequently when the peptide’s address domain contacted the receptor first than when its message domain did (Ciemny and Kmiecik 2026).

#### Timing

The unrestrained and contact-guided docking runs of a 6-residue peptide against a 41-residue receptor (PDB 2DS8, chain B) completed in 20 min 15 s and 20 min 45 s, respectively, on a single core of an AMD Ryzen 9 5950X processor. For comparison, docking a 10-residue peptide to a 258-residue receptor with default settings required approximately 2 h on the same processor (Nithin et al. 2026).

### Troubleshooting

- Select the receptor chain explicitly when the input file contains the bound peptide; otherwise the peptide stays in the simulated system and the calculation is no longer a docking run.
- `--reference-pdb` serves only for evaluation. Supplying it does not bias sampling, but omitting it removes the RMSD and fnat reporting on which the analysis below depends.
- Cofactors, metal ions and bound ligands are not represented in the CABS model. With the default rigid receptor this is usually immaterial, but a metal-binding receptor simulated with a more permissive restraint scheme may distort around the unoccupied site.
- Fixing `--random-seed` makes a run repeatable; comparing runs with different seeds indicates how reproducible the selected poses are.

### Protocol 4 | Cyclic Peptide–Protein Docking

#### Objective

Perform local docking of backbone-cyclic and disulfide-constrained peptides using approximate binding-site information.

#### Input

CABS-flex standalone 3 uses the `CABSdock` command to sample the positions, orientations, and conformations of cyclic peptides on a receptor surface. For local docking, distance restraints guide the peptide toward the expected binding site. Specify the receptor as a local PDB file or a PDB identifier, appending the receptor chain after a colon. Supply the peptide sequence with an optional three-state secondary-structure assignment (H, E, C) after a colon, as described in Protocol 3. We use two complexes from the benchmark by (Zalewski et al. 2025): the cyclic hexapeptide PKIDNG bound to HIV-1 integrase (PDB 3WNE) illustrates backbone cyclization, whereas the MP-2 (M9A) peptide bound to streptavidin (PDB 1HQQ) illustrates docking with two disulfide bonds.

#### Minimal command

For a backbone-cyclized peptide, specify the receptor, the peptide sequence, and the head-to-tail linkage:

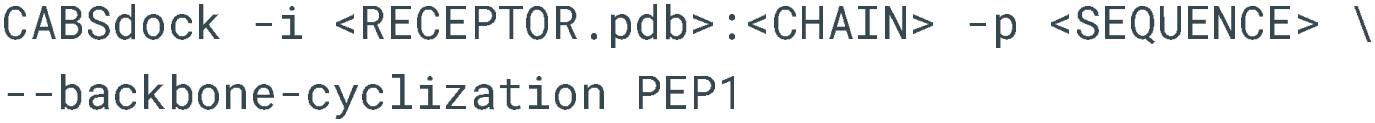

This command specifies head-to-tail cyclization, while the examples below show how to add binding-site restraints for local docking and specify disulfide bonds where applicable.

#### Commands used here

For each local docking calculation, we chose the receptor interface residue closest to the center of mass of the experimental interface. The anchor was residue 169 of chain A in 3WNE and residue 45 of chain A in 1HQQ. The complete restraint files used for both complexes are provided in the accompanying materials. Following (Zalewski et al. 2025), we added one Cα–Cα distance restraint between this receptor residue and each peptide residue. The four numerical fields specify the target distance, tolerance width, lower penalty weight, and upper penalty weight, respectively.

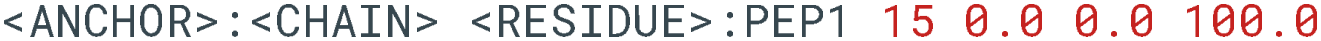

Use one record per peptide residue and supply the file with `--ca-rest-file`. `PEP1` identifies the first peptide supplied to the calculation. With these settings, anchor–peptide Cα distances up to 15 Å incur no penalty, and larger distances are strongly penalized. The radius used in the benchmark was 15 Å for peptides of up to 14 residues and 20 Å for longer ones (Zalewski et al. 2025). In the commands below, `-R` supplies the experimental complex for evaluating the sampled poses. For 3WNE, use the following command:

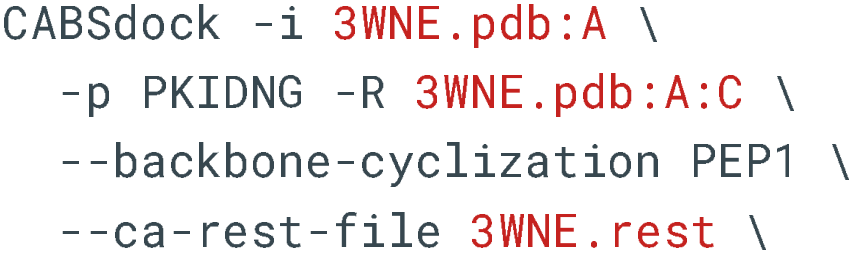
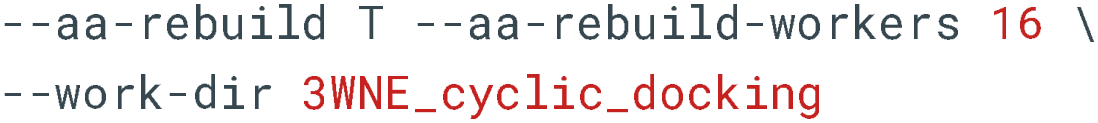

For 1HQQ, specify Cys2–Cys7 and Cys3–Cys13 separately using the numbering of the peptide supplied to `CABSdock`:

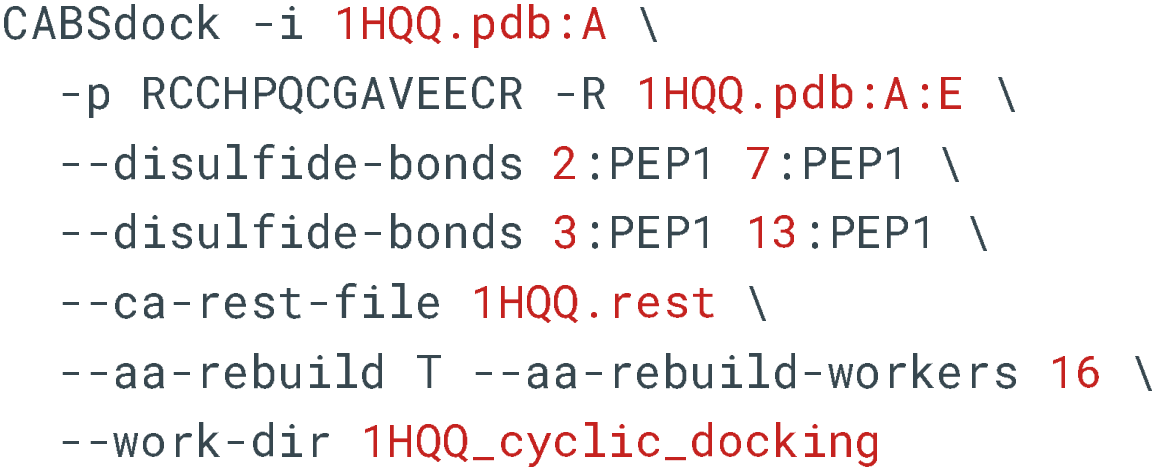

#### Defaults and deviations

The receptor–peptide restraints define the binding region. The `--backbone-cyclization` and `--disulfide-bonds` options specify linkages within the peptide. During coarse-grained sampling, distance restraints guide the peptide toward the corresponding closure geometries. During all-atom reconstruction, MODELLER applies topology patches to establish covalent connectivity and optimize the local geometry. The two calculations saved 10,000 coarse-grained conformations each. By default, `CABSdock` reconstructs the ten medoids. We reconstructed the full trajectories with `--aa-rebuild T` and used 16 parallel workers (`--aa-rebuild-workers 16`) to assess closure across the sampled ensemble.

#### Expected output

For 3WNE and 1HQQ, the sampled poses with the lowest RMSD recovered 50.0% and 51.5% of native contacts, respectively. The rank-1 models recovered 28.6% and 33.3%, respectively. In both systems, the lowest-RMSD sampled pose was absent from the ten medoids selected after filtering and clustering.

Full-trajectory reconstruction also allowed us to assess the geometry of the peptide linkages. For 3WNE, the distance between the terminal Cα atoms exceeded the 4.3 Å backbone-closure threshold in 99.3% of coarse-grained conformations and in only 0.1% of the corresponding all-atom models after reconstruction. For 1HQQ, each disulfide bond exceeded the 2.5 Å distance threshold in 1.8% of reconstructed frames. All ten reconstructed medoids in each system satisfied the respective closure criteria.

#### Timing

The 3WNE and 1HQQ calculations completed in 7.66 and 7.87 h, respectively. Coarse-grained sampling required 2.19 and 1.86 h, while full-trajectory all-atom reconstruction took 5.47 and 6.01 h, respectively, using 16 parallel workers.

### Troubleshooting

- Assess ring closure and disulfide geometry in the reconstructed all-atom models. During coarse-grained sampling, the linkage restraints allow deviations from the target distances, as illustrated by 3WNE.
- If full-trajectory reconstruction runs out of memory, reduce the number of parallel workers, for example from `--aa-rebuild-workers 16` to `--aa-rebuild-workers 4`.
- If a covalent link is missing, check peptide numbering and look for MODELLER patching warnings in the reconstruction log (Protocol 2).
- After CABS-dock reconstruction, cyclic peptide docking poses can be further refined using the Rosetta-based protocol described by Zalewski et al. (2025).

### Protocol 5 | Visualization and Interactive Analysis of Peptide–Protein Docking Trajectories

#### Objective

Visualize and analyze peptide–protein docking trajectories, including sampled conformations, energy landscapes, and residue contacts.

#### Input

Beyond evaluating docking accuracy and selecting representative models, CABS-flex provides tools for examining how molecular conformations and interactions vary across sampled trajectories. The main modeling workflows provide automated visualization scripts, animations, contact maps and interactive reports, so you can analyze a whole ensemble instead of reducing it to a few predicted structures. The p53–MDM2 complex (PDB 1YCR) illustrates these capabilities in the context of peptide–protein docking (Figure 5). Chain A of the experimental complex defines the receptor, and the p53 transactivation-domain peptide (SQETFSDLWKLLPEN) enters as a sequence.

**Figure 5.**
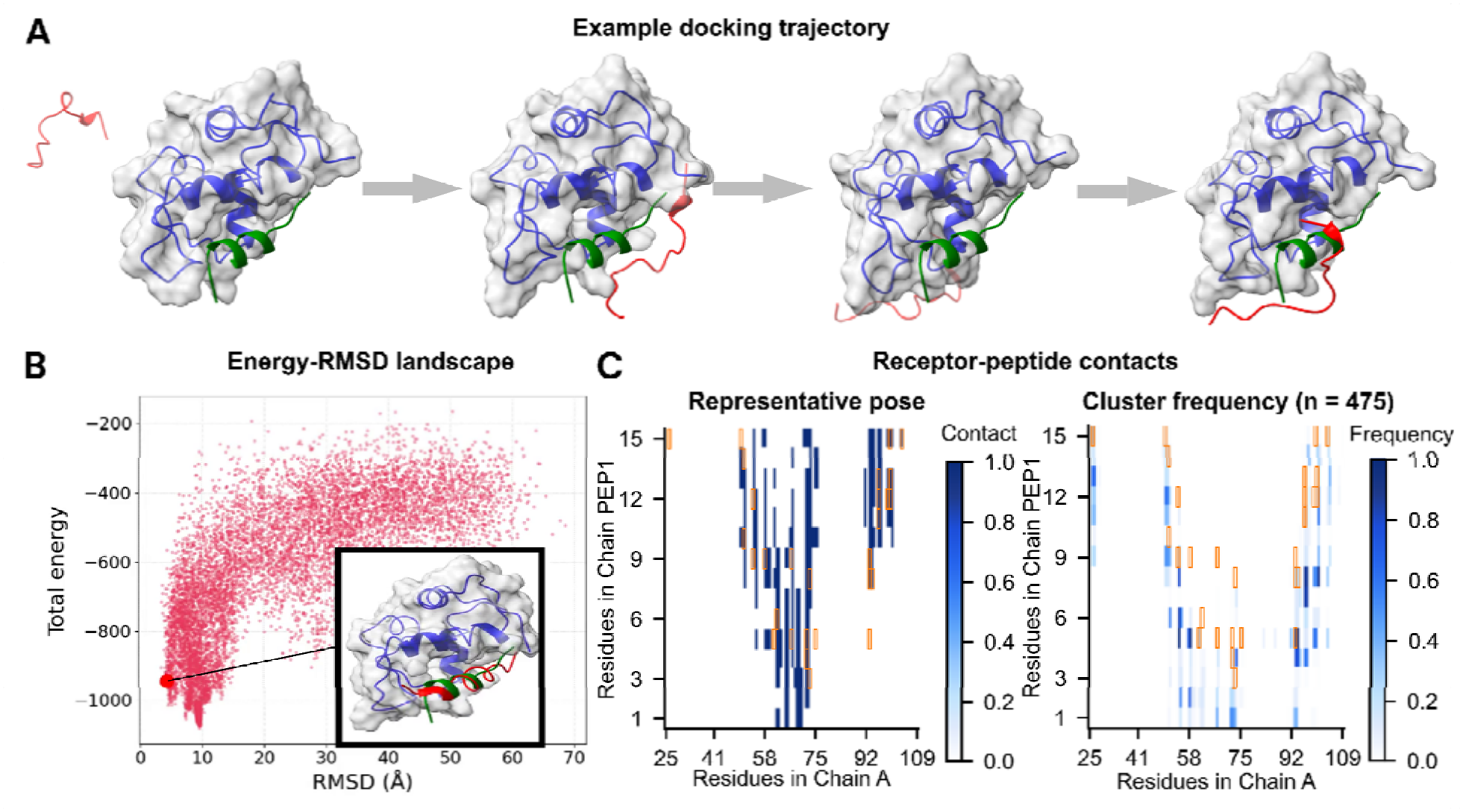
Visualization and analysis of peptide–protein docking ensembles using CABS-flex standalone 3. The p53–MDM2 complex (PDB 1YCR) illustrates complementary approaches to analyzing docking trajectories. (A) Representative snapshots from an example docking trajectory, showing peptide conformational changes relative to the receptor and experimental binding mode. (B) Total energy versus peptide RMSD for sampled conformations, with a selected structure displayed at its corresponding position in the distribution. (C) Receptor–peptide contact maps for a representative pose (left) and the corresponding cluster of 475 conformations (right). Blue indicates modeled contacts or their frequencies, while orange rectangles mark native contacts from the experimental structure. An accompanying trajectory animation is provided as Supplementary Video S1.

#### Minimal command

Add the corresponding options to any docking run to request the visualization outputs:

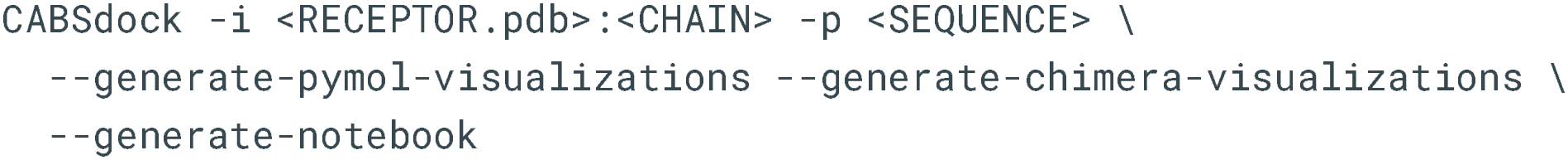

#### Command used here

The following command extends the basic docking workflow with additional sampling and visualization outputs:

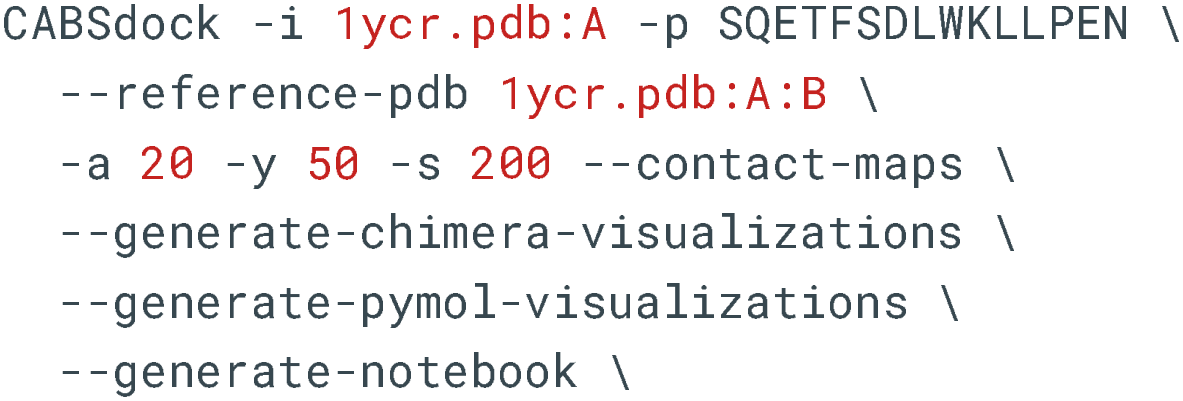
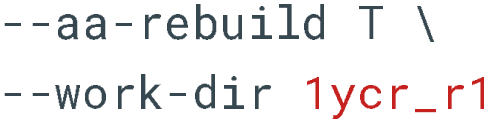

#### Defaults and deviations

The experimental complex serves as a reference for structural evaluation, and the peptide docks without binding-site restraints. Compared with the default docking settings, this command raises the number of Monte Carlo steps between saved conformations to 200; `-a 20` and `-y 50` restate the defaults. We performed three independent docking runs to explore alternative peptide binding conformations. The best-of-ten Cα RMSD values were relatively consistent across runs (4.21, 5.04, and 5.40 Å), whereas the top-ranked poses showed greater variability (8.21, 5.04, and 9.70 Å, respectively), highlighting the difference between sampling near-native poses and their ranking.

#### Expected output

The `--generate-pymol-visualizations` and `--generate-chimera-visualizations` options produce ready-to-use scripts for PyMOL (Schrödinger LLC 2015) and ChimeraX (Pettersen et al. 2021), respectively. These include loading and aligning models, displaying structural ensembles, coloring structures by secondary structure or residue-level fluctuations, visualizing distance restraints, and generating molecular animations. For docking simulations, CABS-flex additionally generates `make_movies.py`, which uses ChimeraX and FFmpeg to create trajectory movies and animated analysis plots.

For example, the following command generates a peptide docking trajectory animation together with an animated energy-versus-RMSD plot:

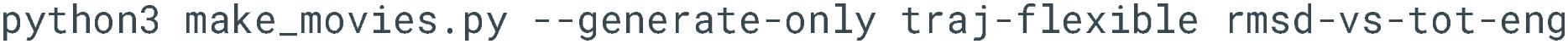

You can also combine the two animations to display the sampled molecular conformation alongside its corresponding position in the energy–RMSD landscape:

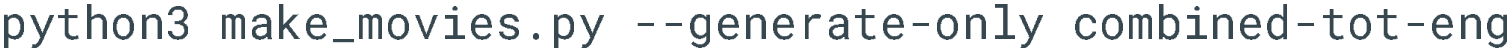

Figure 5A illustrates an example docking trajectory, showing successive peptide conformations relative to the receptor and the experimental binding mode. Figure 5B relates a selected sampled structure to the energy–RMSD distribution, connecting the three-dimensional binding pose with its position in the sampled conformational landscape. The corresponding animation is provided as Supplementary Video S1.

The `--generate-notebook` option supports interactive exploration, producing an editable Jupyter notebook (`report.ipynb`) and an HTML report (`report.html`). These reports combine molecular visualization with structural analyses, including RMSF profiles and contact maps, allowing users to inspect individual models and compare conformational variability across the ensemble.

Contact-frequency analysis provides a complementary view of peptide–receptor interactions (Figure 5C). The contact map of a representative docking pose identifies interactions present in that individual structure, whereas the corresponding cluster map summarizes their frequency across 475 conformations. Orange rectangles mark native contacts, defined from the experimental complex, in both maps. Their comparison distinguishes contacts recovered by the representative pose from those consistently sampled across the cluster and reveals which native interactions persist and which form only intermittently.

Together, these visualization and analysis tools support interpretation of docking trajectories beyond the final ranked models, linking individual conformations, energy landscapes, and interaction patterns within the sampled ensembles.

#### Timing

Coarse-grained sampling for the 1YCR docking runs required approximately 12 h 20 min per run on a single core of an AMD EPYC 9654 processor. Full-trajectory all-atom reconstruction required 12–14 h on the same processor using six parallel workers, while reconstruction of run 1 took approximately 7 h on an AMD Ryzen 9 5950X using four workers. Movie generation with `make_movies.py` required an additional 37 min, with ChimeraX and ffmpeg using multiple threads.

### Troubleshooting

- To generate all-atom trajectory animations, include `--aa-rebuild T` (or `A`) in the docking command. Without this option, `make_movies.py` falls back to rendering the coarse-grained trajectory rather than the all-atom models shown in Figure 5 and Supplementary Video S1. Minimization of full trajectories must be requested separately, as it is not enabled by default.
- Generation of energy–RMSD animations require RMSD data, which are calculated when a reference structure is supplied during the docking simulation using --reference-pdb.
- `make_movies.py` requires ChimeraX and FFmpeg on the PATH.
- Contact-map generation scales quadratically in memory with system size and can be omitted for large receptors.
- Notebook and HTML report generation has not been tested on very large systems and may become impractical.
- Use `--save-cabs-files` (`-S`) to save the sampled trajectory as a `.cbs` archive. The archive can subsequently be loaded with `--load-cabs-files` (`-L`) to repeat post-processing without rerunning Monte Carlo sampling.
- For troubleshooting failed or interrupted calculations, `--debug` saves additional diagnostic files, while `--log` records console output in `CABS.log`.

### Case Study: CABS-flex Conformational Ensembles in Downstream Small-Molecule Docking

Receptor conformational flexibility is an important consideration in structure-based ligand docking and virtual screening. Previous work has evaluated CABS-flex-generated receptor ensembles in virtual screening, reporting performance comparable to ensembles obtained from explicit-solvent molecular dynamics for a selected set of protein targets (Yang 2024). More recently, CABS-flex was incorporated into a computational and experimental workflow investigating rapamycin binding to FKBPL (Li et al. 2026). Here, we further explore the use of CABS-flex conformational ensembles in small-molecule docking, focusing on how alternative restraint strategies influence the accessibility of a ligand-binding pocket in T4 lysozyme L99A.

The T4 lysozyme L99A mutant provides a useful model system because its ligand-free (apo; PDB 4W51) and ligand-bound (holo; PDB 4W58) crystal structures differ in the position of a helix adjacent to the binding pocket (Figure 6, upper left). This displacement is associated with changes in the geometry of the binding site, while elevated crystallographic B-factors in the relevant region suggest increased local structural mobility. Docking into the rigid apo structure yields a closest sampled ligand pose with a heavy-atom RMSD of 3.33 Å relative to the experimental holo pose, compared with 0.83 Å when using the holo receptor (Figure 6, lower left). This difference motivates exploring whether CABS-flex can generate alternative receptor conformations that better accommodate the ligand.

**Figure 6.**
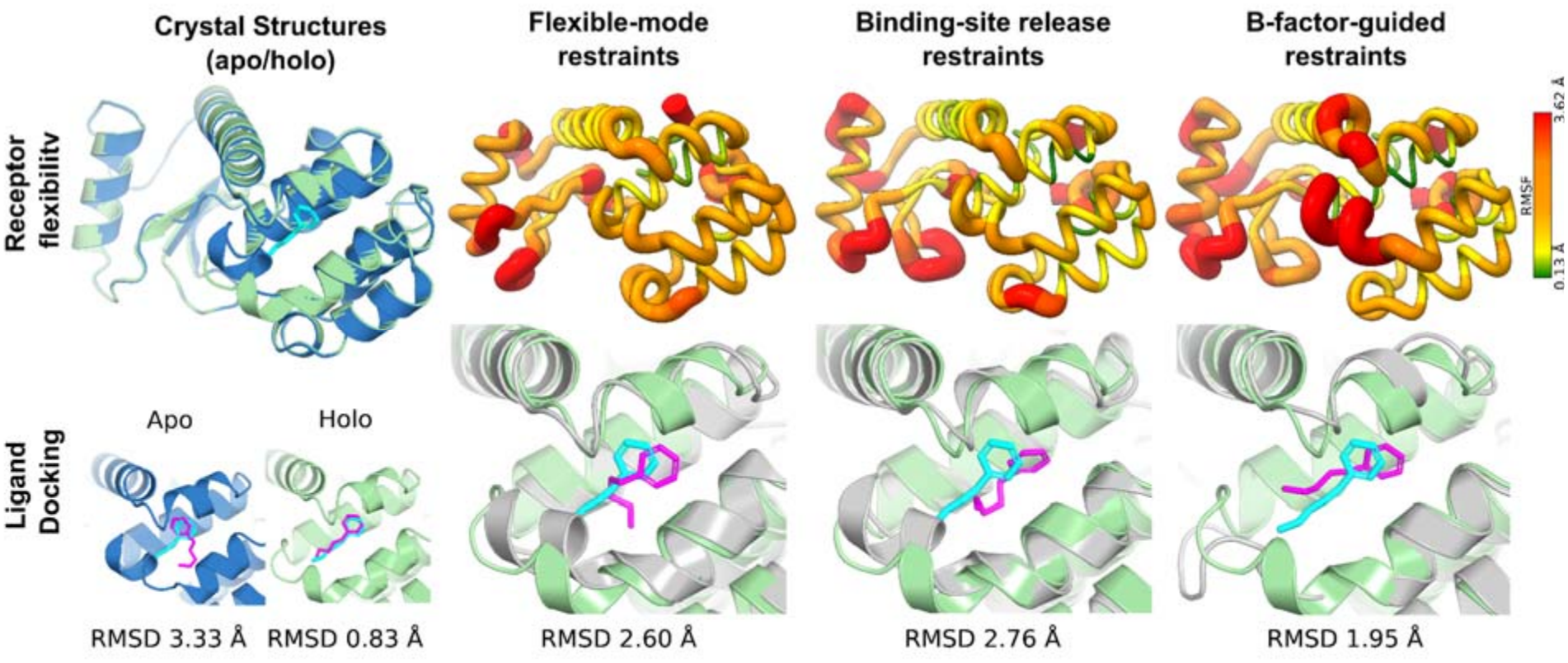
Effects of restraint-guided receptor flexibility on small-molecule docking into T4 lysozyme L99A. The upper row compares the apo and holo crystal structures, highlighting a displacement of the helix adjacent to the ligand-binding pocket, followed by residue-wise RMSF mapped onto receptor conformations generated using flexible, binding-site-release, and B-factor-guided restraints. The lower row shows the corresponding ligand docking results, including rigid docking into the apo and holo structures. Docked ligand poses are shown in cyan and the crystallographic ligand pose in magenta. RMSD values indicate the closest sampled ligand poses relative to the experimental reference, rather than necessarily the top-ranked docking solutions.

Starting from the apo structure, we examined three restraint strategies: the default `flexible` mode, a modified restraint scheme allowing increased mobility around the binding pocket (*binding-site release*), and B-factor-guided restraints. The upper row of Figure 6 compares the resulting receptor flexibility profiles, with RMSF mapped onto representative structures. The three schemes produce different spatial patterns of flexibility, illustrating how restraint selection can influence conformational sampling, including regions surrounding the binding pocket.

In the B-factor-guided approach, residues were assigned to four categories based on quartiles of their crystallographic Cα B-factors. Regions with higher B-factors were assigned weaker or fewer restraints, allowing greater conformational exploration, while more ordered regions were stabilized. The resulting restraint assignments were supplied through the `manual` mode:

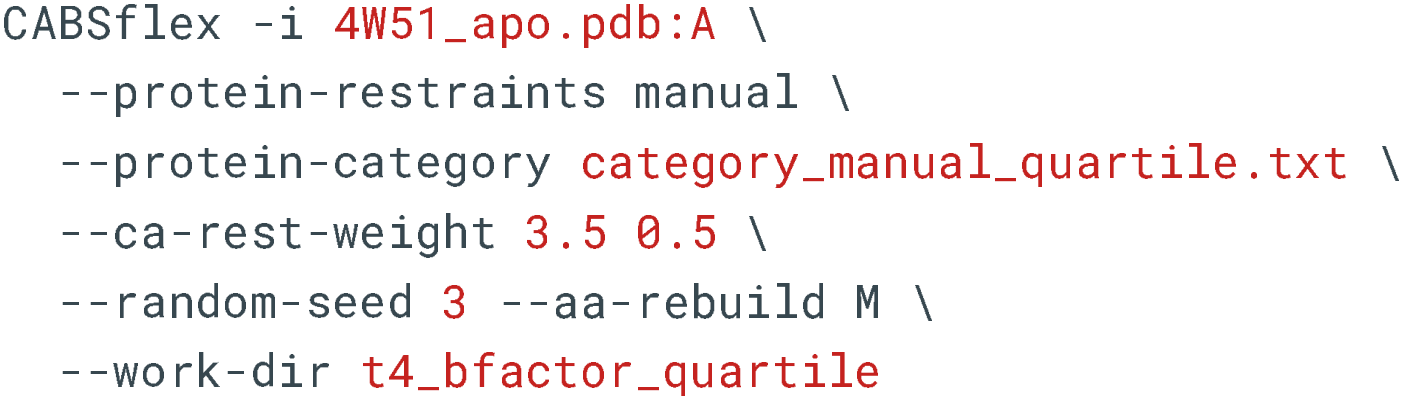

Representative conformations from each ensemble were reconstructed to all-atom resolution and used as receptors for docking with AutoDock Vina (Eberhardt et al. 2021). The lower row of Figure 6 compares the closest sampled ligand poses obtained with the three restraint strategies. The `flexible` and binding-site-release schemes yielded ligand RMSDs of 2.60 and 2.76 Å, respectively, whereas B-factor-guided sampling produced a pose at 1.95 Å. As illustrated in Figure 6, the corresponding receptor conformation exhibits a displacement of the helix adjacent to the binding pocket, creating additional space to accommodate the ligand. This structural rearrangement provides a plausible explanation for the improved docking result compared with the rigid apo receptor. Complete simulation configurations, restraint definitions, and docking input files are provided in the accompanying Mendeley Data repository (DOI: 10.17632/s9d2mn2twn.1).

These preliminary results highlight both the potential and current limitations of ensemble-based docking. The reported RMSDs represent the closest sampled ligand poses rather than necessarily those selected by the docking scoring function. Notably, only one of the ten B-factor-guided receptor conformations yielded a ligand pose below 2.5 Å, emphasizing that generating ligand-compatible receptor conformations and reliably identifying near-native docking poses are distinct challenges. Nevertheless, the observed helix displacement and improved ligand accommodation suggest that restraint-guided relaxation of binding pockets is a promising strategy. Further studies across diverse protein–ligand systems are needed to assess its general applicability and develop reliable approaches for selecting receptor conformations and ranking ligand poses.

### Practical Considerations for Simulation Setup and Analysis

The reliability of CABS-flex modeling depends on appropriate restraint selection, sufficient conformational sampling, and careful interpretation of the resulting ensembles. Structural information used to guide simulations should be distinguished from independent evidence used for validation. Experimental distance constraints and predicted contacts may require assumptions when translated into CABS pseudoatom restraints. Their influence can be assessed by varying restraint weights or comparing simulations with selected restraints omitted. Agreement with imposed restraints demonstrates consistency with the supplied information but does not independently establish model accuracy.

The coarse-grained representation also determines which structural features can be modeled reliably. CABS captures important aspects of protein backbone geometry, secondary-structure preferences, and residue interactions while treating solvent and atomic details implicitly. Ligands, cofactors, and other non-protein components are not explicitly represented in standard simulations. Their absence may be important when protein conformations depend on interactions with these components. Structural restraints can help preserve selected regions, but they do not replace a detailed description of the missing interactions. Moreover, Monte Carlo trajectories do not have a calibrated physical timescale, and their conformational populations should not be interpreted directly as equilibrium probabilities or kinetic measurements.

Reproducible calculations require recording input structures and sequences, restraint definitions, software versions, simulation parameters, and random seeds. CABS-flex records most of this automatically. The `--save-config` option writes the complete set of simulation parameters to a configuration file, which `--config` reads back to repeat the calculation, and `--restraints-output` lists the restraints actually applied. The `--save-cabs-files` option archives the simulation itself: the resulting `.cbs` file stores the random seed, the Monte Carlo parameters and the restraint definitions together with the trajectory, and `--load-cabs-files` restores it, so a trajectory can be rescored or reanalysed later, for instance against a reference structure unavailable at the time, without repeating the sampling. Depositing the configuration file and the `.cbs` archive alongside the input structures therefore makes a calculation reproducible with a single command.

A fixed random seed facilitates repetition of a simulation, whereas independent runs with different seeds help assess the variability and robustness of the results. Comparing fluctuation profiles, contact patterns, and representative clusters across runs can help determine whether the conclusions are sensitive to sampling conditions. When experimental reference structures are available, evaluation should distinguish the closest sampled conformations from models selected by scoring or clustering. For downstream applications, reconstructed all-atom models should also be checked for steric clashes, covalent connectivity, and appropriate side-chain geometry. The check matters most for cyclic and disulfide-bonded peptides, where reconstruction continues with a warning rather than an error if the covalent patch cannot be applied (Protocol 2).

Computational cost depends on system size, sampling parameters, and the selected analysis and reconstruction options. The accompanying Application Note provides representative runtimes and scaling results (Nithin et al. 2026). For larger systems, generating additional analysis outputs or reconstructing complete trajectories can substantially increase computational requirements. Users should therefore select sampling and output settings according to the objectives of the calculation, balancing conformational exploration, computational cost, and the level of structural detail required.

### Outlook: Integrating CABS-Based Modeling with Artificial Intelligence

Recent advances in AI-based modeling have expanded the range of methods available for predicting and sampling protein conformational ensembles (Jing et al. 2026). CABS-flex can already incorporate AI predictions into a simulation, as illustrated by the IL-8 example in Protocol 1. The AlphaFold model provides the starting coordinates, while the pLDDT-guided mode uses prediction confidence together with secondary-structure information to define distance restraints (Wróblewski and Kmiecik 2024). Predicted residue contacts can also be supplied as restraints. An open question is when these contacts add useful information beyond that contained in the starting structure and its confidence scores.

AI could also contribute to the CABS energy function and sampling procedure. Learned interaction terms could complement the existing knowledge-based potentials while retaining the computational advantages of the coarse-grained representation (Poma et al. 2026). Generative models offer a complementary way to guide sampling. Murtada et al. (2026) used a model trained on molecular dynamics trajectories to generate protein conformational trajectories, while Beránek et al. (2026) used an autoencoder to propose conformations during Monte Carlo sampling. In CABS-flex, a generative model could similarly propose conformational moves for evaluation with the CABS energy function. Another possibility would be to use information from one sampled ensemble to adjust restraints for subsequent simulations.

CABS-flex standalone 3 makes an efficient coarse-grained simulation engine available to other groups as an open-source package (Nithin et al. 2026). Its use for protein flexibility modeling builds on earlier comparisons with all-atom molecular dynamics simulations and experimental NMR ensembles (Jamroz et al. 2013, 2014; Wróblewski and Kmiecik 2024). The engine can already be used within AI-based workflows to explore conformations consistent with a predicted structure or set of contacts. Access to the underlying energy function and sampling code also gives researchers a starting point for building hybrid methods of their own, combining what an AI model can learn from data with what a restraint-guided simulation can explore for a particular protein or complex.

## Conclusions

The protocols presented here demonstrate how CABS-flex standalone 3 can be used to explore protein flexibility, model peptide structures, and dock peptides to proteins. Across these applications, configurable distance restraints allow users to incorporate experimental or predicted structural information into conformational sampling. The resulting ensembles show where a protein can accommodate local motion, which folds are compatible with a peptide’s covalent topology, and how a known intermolecular contact can narrow the range of plausible binding poses. By combining an efficient simulation engine with restraints tailored to the biological question, CABS-flex can turn even limited structural information into testable hypotheses about protein flexibility and molecular recognition.

## Supplementary Material

The animation is available as Supplementary Video S1.

## Acknowledgments

S.K. acknowledges funding from the National Science Centre, Poland (2025/59/B/ST6/01643). We gratefully acknowledge Polish high-performance computing infrastructure PLGrid (HPC Centers: ACK Cyfronet AGH, WCSS) for providing computer facilities and support within computational grant no. PLG/2026/019105.

## Author Contributions

**Nithin Chandran:** Conceptualization, methodology, validation, writing – original draft, writing – review & editing.

**Sebastian Kmiecik:** Conceptualization, funding acquisition, writing – original draft, writing – review & editing.

## Data Availability Statement

Simulation inputs and outputs, restraint definitions, analysis scripts, and AutoDock Vina docking results supporting the examples in this manuscript are deposited in Mendeley Data with DOI:10.17632/s9d2mn2twn.1. Experimental reference structures are available from the Protein Data Bank and the AlphaFold DB under the accession codes specified in the corresponding protocols. The animation is available as Supplementary Video S1. CABS-flex standalone 3 source code and documentation are freely available at https://github.com/LCBio/CABSflex_standalone and https://cabsflex.lcbio.pl.

## AI Disclosure Statement

The authors employed AI tools from OpenAI (ChatGPT and Codex), Google (Gemini, AI Studio, and Antigravity), and Anthropic (Claude, Claude Code, and Claude Science), through both conversational interfaces and agentic coding environments, during the preparation of this manuscript to assist with drafting and improving the clarity of the text. These tools also assisted in developing and refining code for running simulations, plotting simulation results, and assembling figure panels. Locally deployed AI models (Google Gemma via Ollama) were additionally used for conversation tracking and context management within the agentic workflows. The figures were produced from the original scientific data using author-reviewed code rather than generated directly by AI tools. The authors reviewed, verified, and, where necessary, revised the AI-assisted content and code, and take full responsibility for the data, analyses, scientific content, visual design of the figures, and final publication.

